# Treeline: losslessly compressing genetic variation datasets with minimal memory overhead

**DOI:** 10.64898/2026.12.23.773984

**Authors:** Daniel W. Feng, Jae Young Baik, Amber Shen, Luke O’Connor

## Abstract

**Motivation:** Losslessly compressing biobank-scale genetic variation datasets can greatly expedite genetics research. However, compression algorithms can demand high memory requirements and subsequent compute costs.

**Results:** We propose Treeline, a novel algorithm that losslessly compresses genetic variation datasets with minimal memory requirements. Treeline consists of a fixed-length sliding window over variants, guaranteeing O(*nm*) runtime and O(*n*) memory for *n* haplotypes and *m* variants. We benchmark Treeline against methods GRGL and Kodama, finding that Treeline requires 1-2 orders of magnitude less memory on 1000 Genomes and All of Us v9 datasets while maintaining comparable runtimes and compression. As a demonstration, Treeline compresses the All of Us v9 chromosome 1 .vcf.gz from 354.7 to 9.1 GB with a maximum RAM of 0.48 GB/CPU over one day of runtime, culminating in an algorithm compute cost under 30 USD.

**Availability:** Treeline is implemented and freely available at https://github.com/dfeng314/Treeline and archived at https://doi.org/10.5281/zenodo.25575092.

**Contact:** Contact.

**Supplementary Information:** Supplementary information is provided online.

## Introduction

The recent growth of genetic variation datasets into the millions of haplotypes provides new opportunities for genetic discovery (Abdellaoui *et al*. 2023). However, these terabyte-magnitude increases in size can also make comprehensive analyses prohibitively costly or time-consuming (Mbatchou *et al*. 2021, Bick *et al*. 2024, Carss *et al*. 2025), motivating losslessly compressed representations of these datasets. Especially valuable are representations that allow researchers to directly perform statistical operations on the underlying data without decompression (Loh, Baym, and Berger 2012). A particularly important statistical operation to maintain is genotype matrix-vector multiplication, which limits genome-wide association studies.

A promising approach to losslessly compress genetic variation datasets is to leverage the fact that genomically-nearby variants share very similar ancestral histories in a population, causing linkage disequilibrium. This enables a single ancestral history to encode the carrier information pertaining to many nearby variants at once (Altshuler, Donnelly, and The International HapMap Consortium 2005, Kelleher *et al*. 2019) and has been formalized by Ancestral Recombination Graphs, or ARGs (Griffiths and Marjoram 1997). However, ARGs are not ideal for matrix multiplication.

Two recent lossless compression methods that leverage linkage disequilibrium while maintaining matrix multiplication are the Genotype Representation Graph Library (GRGL, 2025) and Kodama (2026), which construct Genotype Representation Graphs (GRGs) and Linear ARGs from datasets, respectively (DeHaas, Pan, and Wei 2025, Shen *et al*. 2026). A GRG is a directed acyclic graph such that each variant maps to a node, haplotypes map to leaves, and precisely one path exists between a variant and haplotype node if and only if the haplotype is a variant carrier (DeHaas, Pan, and Wei 2025). A Linear ARG is a generalization of GRGs such that each edge has an integer weight and multiplies the number of effective “paths” between nodes. GRGL functions by discretely partitioning the input dataset into genomic intervals, inferring an ancestry on each, and nontrivially merging these ancestries into one graph. In contrast, Kodama scans the entire input dataset in genomic order from both sides to determine a “brick graph,” which roughly denotes possible pairs of ancestrally nested variants, and then removes redundancies from this genome-sized intermediate. Upon developing Kodama, Shen *et al*. demonstrated a tradeoff between these two methods; while Kodama achieves roughly twofold greater compression relative to GRGL version 2.0, running Kodama itself is significantly more expensive because it loads large chunks of the genome into memory at once (Shen *et al*. 2026). This loading is necessary for Kodama to identify redundancies, requires a higher-cost compute node with greater memory requirements, and subsequently incurs a worst-case financial cost roughly quadratic to chromosome length despite linear runtime.

## Contributions

Here, we present a new lossless compression algorithm, Treeline, that compresses biobank-scale genetic datasets with orders of magnitude lower memory requirements than both Kodama and GRGL, achieves comparable compression, and maintains statistical operability. Treeline iteratively constructs a GRG from a single, left-to-right uninterrupted scan of the dataset in genomic order. Upon encountering a variant, we immediately modify the GRG to encode its carrier set – effectively “inserting” the variant into the GRG. However, we then additionally archive to disk – or “delete” – the GRG information pertaining exclusively to the variant inserted *k* insertions ago, reasoning that holding variant information from distant genomic regions should provide no substantial compression benefit due to the limited range of linkage disequilibrium. Treeline therefore resembles a “sliding window” approach that reflects the continuous but local nature of linkage disequilibrium, allowing us to circumvent holding genome-sized objects in memory.

In Methods, we begin by describing the Treeline algorithm in detail. We then prove that Treeline has a theoretical asymptotic runtime linear to input and, critically, a memory complexity linear to haplotype count and disconnected from genome length. In Results, we benchmark Treeline against GRGL and Kodama on the recent genomic datasets 1000 Genomes expanded Phase 3 (1000 Genomes Project Consortium *et al*. 2015, Byrska-Bishop *et al*. 2022) and All of Us v9 (Bick *et al*. 2024). On both 1000 Genomes and All of Us, Treeline achieves comparable compression to GRGL and Kodama while requiring orders of magnitude less memory. We also demonstrate that Treeline’s output maintains lossless statistical operability, performing multiplications at a speed comparable to that of Kodama output.

## Methods

Given a genetic variation dataset and binary matrix X ∈ {0, 1}^*n* x *m*^, let *n* be the number of sequenced haplotypes and *m* be the number of variants. Variants are indexed in genomic order by 0 ≤ *i* < *m*, and *C*_*i*_ = {c ∈ [*n*]: X_*ci*_ = 1} denotes the variant carrier set of variant *i*. Treeline compresses datasets by constructing a GRG, so we formally define a GRG representation of a genotype matrix X as a directed acyclic graph such that a) the graph’s *n* leaves correspond to dataset haplotypes, b) the GRG “encodes” a subset of dataset variants; that is, every variant *i* in this subset maps to a node whose set of reachable leaves – from here on called the node’s “leafset” – is precisely *C*_*i*_, and c) there is at most 1 path between any two nodes (a GRG is a multitree). This definition simply rephrases the original definition in which GRGs were proposed (DeHaas, Pan, and Wei 2025) but is more lenient because it leaves ambiguous which variants are encoded by the GRG.

Of course, the goal of lossless compression is to construct a GRG that encodes all of a dataset’s variants (Fig. 1a). Treeline achieves this by beginning from a trivial GRG of *n* leaf nodes, which encodes no variants, and simply encoding variants one at a time in genomic order. Specifically, we scan all variants from *i* = 0 to *i* = *m* - 1 and, upon encountering any variant *i*, “insert” the variant into the GRG – modifying the GRG such that, after insertion, it additionally encodes variant *i*. This “insertion” operation is balanced by archiving to disk, or “deleting” from memory, all nodes and edges reachable exclusively from the variant inserted *k* ago (unreachable from any other variant).

**Figure 1.**
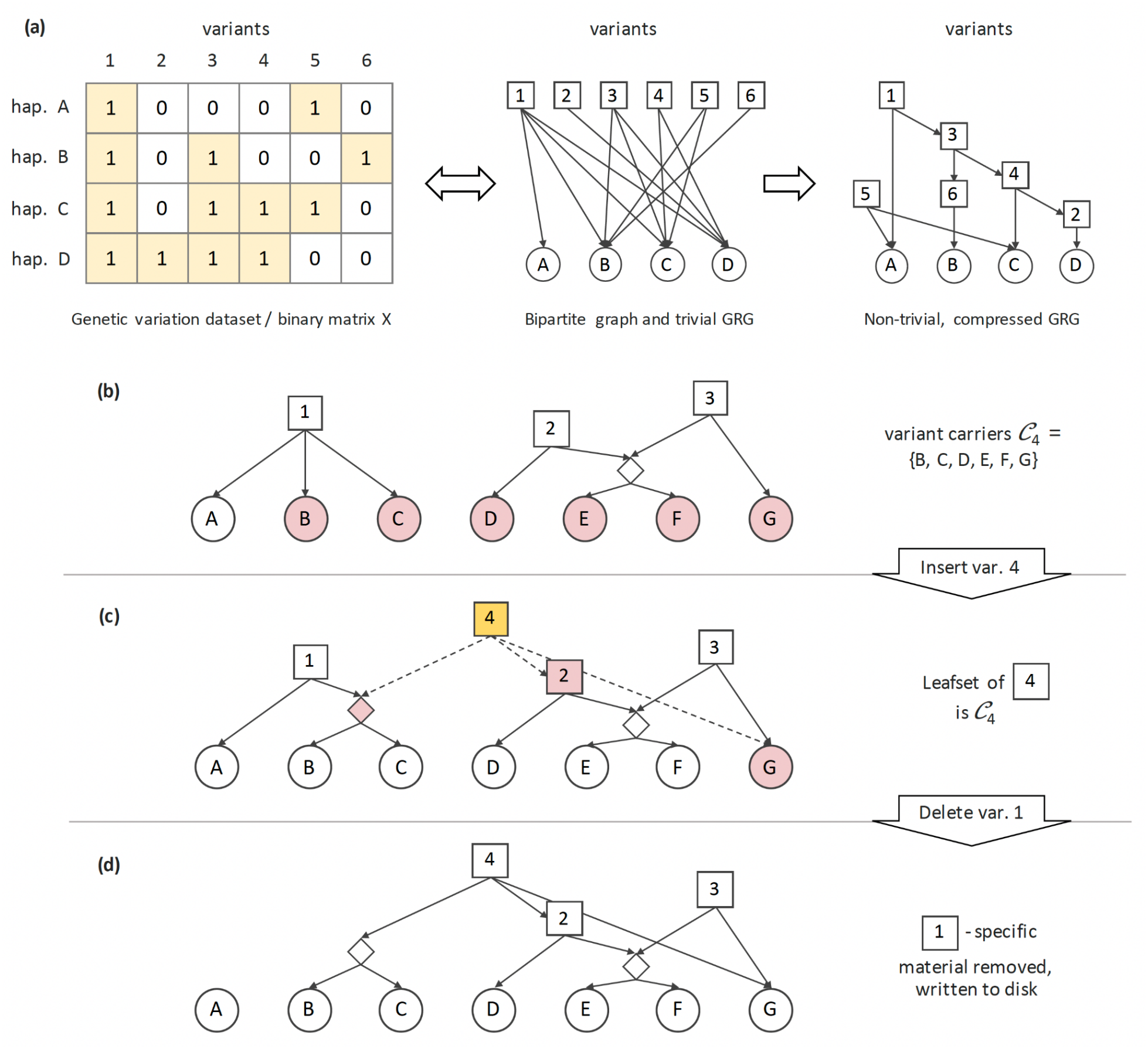
Overview of Genotype Representation Graphs (GRGs) and Treeline. (a) Lossless compression of a toy genetic variation dataset X to a GRG, such that all carriers are reachable from variant-mapped GRG nodes. Compression is quantifiable by the decrease in a trivial bipartite GRG’s edge count (equivalent to matrix sparsity) to that of a nontrivially constructed GRG. (b-d) Example schematics of Treeline’s insertion (b-c) and deletion operations (d) on a second toy dataset with 7 haplotypes. Given a new variant to insert into Treeline’s sliding window, Treeline considers its running GRG (b) and admits the variant’s leafset to an active node set (red). Topological iteration and coalescence yield a smaller active set to which a new node links, completing insertion (c). Deletion consists of removing and writing to disk all running GRG non-leaf material downstream exclusively of the deleted variant’s node (d). Alternate text: A GRG on a toy dataset and schematics of Treeline’s insert and delete operations.

Formalizing these two operations – “insert” and “delete” – resolves Treeline’s logic into a sliding window algorithm of window length *k*:

~~~
initialize GRG
for i from 0 to m + k:
    insert variant i if i is between 0 and m
    delete variant i - k if i - k is between 0 and m
~~~

Therefore, Treeline at any point only maintains in RAM an “in-memory” GRG encoding *k* consecutive variants, but together with archived material on disk constitutes a GRG over all variants considered up to that point.

### Insert Operation

Given an in-memory GRG and variant *i*, the goal of insertion is to modify the GRG such that a) it remains a GRG encoding all variants prior to insertion, and b) there exists a node whose leafset is *C*_*i*_. This can always be trivially achieved by creating a single node directly linking to all leaves *C*_*i*_, but we seek a modification that adds as few new edges as possible. Unsurprisingly, this is fundamentally NP-hard from set packing; establishing a low edge-per-insertion ratio is the heart of Treeline’s performance and remains our most likely target for future improvements.

To achieve this goal, the insertion operation explicitly determines and shrinks a set of “active” nodes – nodes in the GRG that, by construction, have leafsets that are disjoint but union to precisely *C*_*i*_. We initially only mark all carrier leaves *C*_*i*_ as active (Fig. 1b) and, in order to derive a smaller set retaining this property, perform iteration over nodes in topological order from leaves up. If all children of a considered node *u* are active, we remove the children from the active set and make *u* active. If a strict subset of two or more children is active, we remove these children only from the active set and coalesce them under a new active parent node *v*, such that they become reachable from *u* only through *v*. After iteration, we create a final, variant *i*-mapped node that links to all remaining active nodes (Fig. 1c), or directly map *i* to one active node if only one exists. (As an implementation detail, we halt iteration early if all active nodes’ parents have been considered but resulted in no activation, which saves time on inserting rare variants.) Insertion thus follows the pseudocode:

~~~
initialize active node set A with leaves C_i_
for node u in reverse topological order:
    let set S of nodes be the children of u
    if all S in A and |S| ≥ 2:
       remove S from A, add u to A
    elif strict subset S’ of S in A and |S’| ≥ 2:
       remove S’ from A and disconnect from u
       connect S’ to new node v in A
       connect v to u
if |A| ≥ 2, connect A to a new variant i-mapped
node, else map variant i to A[0]
~~~

In addition to creating a node whose leafset is *C*_*i*_, this procedure maintains the GRG’s multitree property because a) active nodes definitionally have disjoint leafsets and thus share no descendents, so a variant-mapped node linking to active nodes cannot have multiple paths to any other, and b) this procedure’s only other graph manipulation, coalescence, is a local edit incapable of introducing additional paths between nodes. Furthermore, the number of active nodes may only decrease over the course of iteration because the activation of one node is preconditioned on the deactivation of at least two others; this number of active nodes after iteration roughly corresponds to the compression cost of inserting variant *i*.

Now, this procedure raises the question of what topological ordering to use, as – while any order yields a correct insertion – different orderings yield varying final active node counts. This ambiguity fundamentally resolves into the question: when multiple nodes may be considered next for the active set – particularly those that share active children, such that activating one node precludes the other – which node is expected to lead to the most parsimonious encoding? One greedy heuristic would be to prioritize the node whose leafset overlaps most with *C*_*i*_ . A second, more genealogically motivated approach would be to select the node used most recently by previously inserted variants, since by expectation variants *j* < *i* with minimum *i - j* share the closest ancestral history with *i*.

Treeline implements both heuristics by assigning a scalar, order-tiebreaking “rank” to each node, prior to iteration, that is a user-specified hyperparameter α-weighted combination of each. Ranks themselves can be calculated in linear time and memory with 2 topologically-ordered node iterations of their own; thus Treeline’s insert operation requires 3 graph traversals in total.

### Delete Operation

The goal of “deleting” variant *i* is simply to remove all GRG non-leaf nodes and edges reachable exclusively from the node *u* to which *i* maps, thus erasing them from memory, and write them directly to disk (Fig. 1d). Note that, if *u* itself is downstream of non-*i* variants, this will result in no graph change whatsoever. This operation is trivial relative to insertion and can be implemented in linear time via the following:

~~~
remove mapping from variant i to u
def attemptDelete(v):
  if v has no parents, no variants map to v, and
     v is not a leaf:
     archive v and outgoing edges to disk
     for all children v’ of v, attemptDelete(v’)
attemptDelete(u)
~~~

This maintains the GRG as a multitree because it cannot add edges. Note that as a result of this implementation, nodes are archived to disk output in topological order.

### Theoretical guarantees

Treeline’s memory complexity is the size of its in-memory GRG at any point. Treeline consists of *m* insertion and deletion operations, each of which runs in linear time to the size of this GRG. Therefore, all theoretical memory or runtime guarantees hinge on upper-bounding the size of this GRG. However, since this in-memory GRG only ever encodes *k* variants at once and deletion ensures the removal of all graph material not downstream of these *k* variants for fixed *k*, deriving an upper bound becomes straightforward:

Theorem 1: The size of Treeline’s in-memory GRG is O(*nk*). Treeline’s asymptotic memory complexity is subsequently O(*nk*), and Treeline’s asymptotic runtime complexity is O(*nmk*). Proof: At any point, the in-memory GRG only consists of graph material downstream of *k* variant-mapped nodes. But a GRG is a multitree, so the subgraph downstream of any one of these *k* nodes is a tree. Each of these trees has at most *n* haplotype leaves. Additionally, each tree has no nodes of outdegree 1, since a) a precondition of creating nodes during both coalescence and active set-linking during insertion is having strictly at least 2 children, b) deletion never removes nodes until their parents have been removed, and c) the GRG is initialized with no nodes of outdegree 1. Therefore, each tree in isolation must be size O(*n*). So, even in the worst case where all *k* trees are completely disjoint excluding leaves, the in-memory GRG is size O(*nk*). □

Therefore, Treeline’s memory is independent of genome length, and its runtime is linear to input. We can prove an even tighter bound by simply verifying Theorem 1 again while acknowledging that the leafset of any variant *i*-mapped node is not an arbitrary subset of 0 to *n* haplotypes, but – by the definition of encoding – precisely *C*_*i*_. This yields that the size of a GRG encoding variants *i* - *k* to *i* is 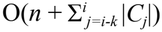 (the additional *n* trivially comes from *n* haplotype nodes). So, Treeline’s memory is proportional to haplotype count and carrier input sparsity over any interval of *k* variants, and runtime is proportional to *k* and carrier sparsity overall. This is relevant because the majority of variants in practical genetic datasets are rare, so carrier sparsity Σ_*i*_ |*C*_*i*_| is significantly smaller than the naive *nm* bound.

### Software Implementation

We have implemented Treeline in C++, ensuring low runtimes for significant algorithmic operations, and provided lightweight Python / shell wrappers for convenience and built-in memory and runtime profiling. Treeline and associated documentation are available at github.com/dfeng314/Treeline. Users supply an indexed .vcf (or .vcf.gz) file and receive node and edge graph binaries of a losslessly-compressed GRG; we read .vcfs with HTSlib (Bonfield *et al*. 2021). We additionally supply lightweight software for adjacent operations, such as a) removing noncarriers from a .vcf, circumventing the need to read large sections of uninformative data while running Treeline, b) verifying that Treeline output faithfully encodes input, c) casting Treeline output to .h5s in Kodama’s output format with h5py (Collette, n.d.), and d) removing from Treeline output nodes with indegree and outdegree (*x, y*) ∈ {(2, 2), (2, 3), (3, 2)}. This fourth software, named “reduce,” has negligible runtime and is motivated by the fact that nodes disproportionately impact the speed of matrix multiplication (Supplement).

## Results

We applied Treeline to two whole-genome sequencing data resources in order to assess its performance. First, we applied Treeline to the expanded 1000 Genomes Phase 3 (*n* = 6,404 haplotypes) resource, specifically compressing all 22 autosomal datasets. These datasets consist of the initial 5,008 1000 Genomes Phase 3 haplotypes and 1,396 additional haplotypes published in 2022 (1000 Genomes Project Consortium *et al*. 2015, Byrska-Bishop *et al*. 2022). Second, we applied Treeline to the significantly larger All of Us v9 (Bick *et al*. 2024, *n* = 1,071,324 haplotypes) chromosome (chr) 1, 11, and 21 datasets made available in August 2026. For benchmarking, we compressed these same datasets with GRGL and Kodama. We specifically assessed GRGL 2.2 (Syam, Adonizio, and Wei 2026) and Kodama 0.1 (Shen *et al*. 2026); we also ran as a secondary comparison for completeness GRGL 2.12, which is more recent, stems from work currently in preprint, and shows considerable increases in speed and compression (DeHaas *et al*. 2026) (Sup. Table 1).

We describe methods’ performances with four standards: peak memory, CPU-time, compression rate, and financial compute cost. We profiled GRGL’s two major steps, a) fitting ancestral histories over genomic intervals and b) merging intervals’ histories together, separately so as not to inflate the peak RAM of one step with that of the other. We refer to these two steps as “GRGL-construct” and “GRGL-merge,” respectively. We do the same for Kodama’s two steps of a) deriving “brick graphs” of nested variant relationships (“Kodama-brick”) and b) removing redundancies from this graph (“Kodama-resolve”). Treeline and GRGL-construct on All of Us datasets were parallelized with 28 CPUs; we standardize all steps’ peak memory per CPU to avoid inflating memory based on parallelization. We ran Kodama on All of Us datasets with dsub workflows to accommodate its higher memory requirements and report maximum allocated RAM as peak memory instead. Pre- and post-processing steps, such as casting Treeline outputs to .h5s in the same format as Kodama (maximum runtime and RAM on All of Us chr 1, 1.9 minutes and 0.32 GB / CPU respectively), are excluded here but shown in the Supplement. Lastly, we assay compression rates using a) “disk factor” – fold decrease in output disk allocation size relative to the native dataset .vcf.gz and b) the number of non-zeros (NNZ) ratio – the fold decrease in methods’ GRG or Linear ARG edge count from the summed carrier count over all dataset variants, which is a metric agnostic to differences in output formatting schemes. Additional profiling details can be found in the Supplement.

### 1000 Genomes

Treeline required orders of magnitude less memory than GRGL and Kodama to compress all 1000 Genomes autosomes. Treeline specifically required 22 MB maximum, while GRGL and Kodama required 210 MB / 3.4 GB and 2.1 GB / 12.9 GB across their 2 steps each, respectively. Treeline also required the least time, compressing all autosomes in 8.4 CPU-hours relative to GRGL’s and Kodama’s 171.38 and 16.5 total CPU-hours (Fig. 2a). (Relative to GRGL, GRGL 2.12 completed compression in a substantially faster time of 11.49 hours.) Treeline’s compression rate (disk factor 8.0, NNZ ratio 20.8) slightly exceeded that of GRGL (disk factor 6.0, NNZ ratio 17.3) and was slightly less than that of Kodama (disk factor 8.7, NNZ ratio 22.8, Sup. Table 1).

**Figure 2.**
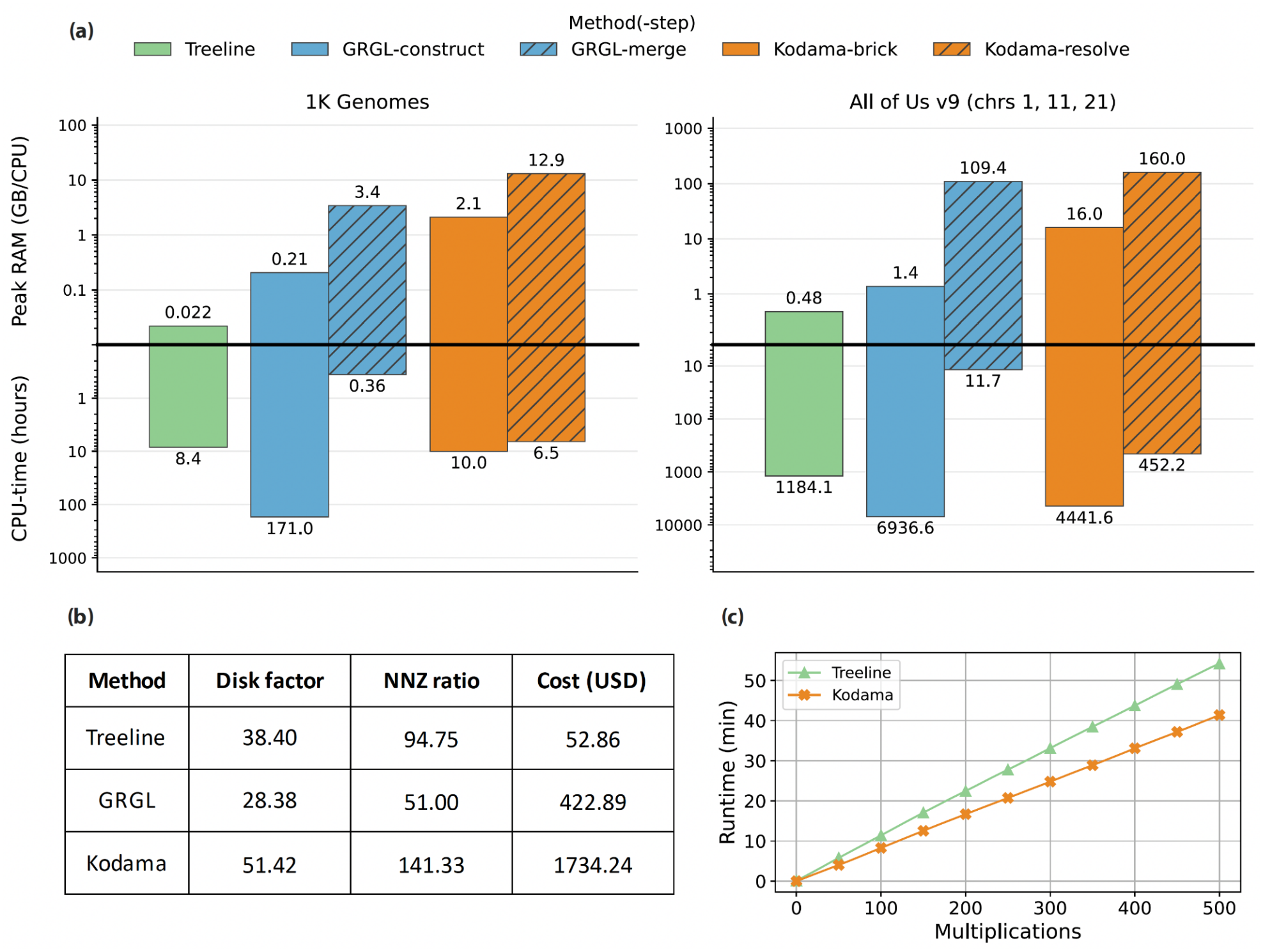
Comparison of compression methods on lK Genomes autosomal datasets and All of Us v9 chromosomes 1, 11, and 21. (a) Peak RAM per CPU and CPU-time required by Treeline, GRGL, and Kodama. For Kodama on All of Us v9 datasets, we report peak d sub-allocated RAM. (b) Achieved compressions (disk factor, Number of Non-Zeros (NNZ) ratio) and financial costs of Treeline, GRGL, and Kodama over All of Us v9 datasets. (c) Matrix multiplication runtimes of Treeline and Kodama outputs on All of Us chr 21. Alternate text: Peak memory, CPU-time, and costs of Treeline, GRGL, and Kodama over assayed datasets with a Treeline matrix multiplication assessment.

### All of Us v9

We observed the same memory, runtime, and compression trends between Treeline, GRGL, and Kodama on All of Us v9 datasets. Treeline required several times to two orders of magnitude less memory than GRGL and Kodama on All of Us v9 chromosomes 1, 11, and 21. Treeline required 0.48 GB per CPU while GRGL and Kodama required 1.4 GB / 109.4 GB and 16 GB / 160.0 GB across their two steps, respectively. Treeline again completed compression faster than both main comparisons, requiring 1184.1 CPU-hours relative to GRGL’s 6948.3 hours and Kodama’s 4893.8 hours (Fig. 2a). GRGL 2.12 required roughly 5 times more memory for -construct and one fourth less for -merge relative to GRGL (7.3 / 82.0 GB), and only 225.66 CPU-hours – making this the fastest of all methods on All of Us datasets (Sup. Table 1). These trends are consistent per-chromosome, with chromosome 1 predictably requiring the most CPU-hours from each method. Treeline specifically required 651.50 CPU-hours for chromosome 1, translating to 23.3 hours in wall clock time (Sup. Table 1).

We found that Treeline’s compression rate (disk factor of 38.40) again exceeded that of GRGL (28.38) and was less than that of Kodama (51.42). This ordering of methods’ disk factors was matched by GRGL’s, Treeline’s, and Kodama’s NNZ ratios of 51.00, 94.75, and 141.33, respectively (Fig. 2b). Interestingly, we found that GRGL 2.12 achieved NNZ ratios much more similar to Treeline but relatively unchanged disk factors. These trends are also consistent per-chromosome (Sup. Table 1).

Lastly, Treeline is significantly cheaper than GRGL and Kodama. Compressing genetic variation datasets of this scale – particularly those such as All of Us, which can only be accessed from official platforms – accrues a compute cost that scales both with required memory and runtime. Calculating costs for Treeline and these two comparisons (Supplement) via All of Us platform pricing yields that Treeline, GRGL, and Kodama required an estimated 52.86, 422.89, and 1734.24 USD to compress these chromosomes, respectively (Fig. 2b). Out of Treeline’s 52.86 USD cost, 29.09 USD was attributable to chromosome 1 (Sup. Table 1).

### Assaying matrix multiplication

To demonstrate that Treeline’s output maintains practical statistical operability, we benchmarked the matrix multiplication runtime of Treeline’s output with that of Kodama. We benchmarked against Kodama because Treeline .h5-casted output, formatted equivalently to Kodama’s output, allows us to reuse Kodama’s multiplication infrastructure directly. We selected the compressed outputs of Treeline and Kodama on All of Us chr 21 and multiplied each with every vector in a set of 500 random normals, finding that Treeline’s and Kodama’s outputs yield multiplication runtimes of 54.2 and 41.4 minutes respectively (Fig. 2c). Kodama was therefore faster by 23.6%, which is consistent with Kodama’s greater NNZ ratio on the dataset. We additionally benchmarked multiplication on 1000 Genomes chr 21, on which Treeline and Kodama have similar NNZ ratios, and found that Treeline is slightly faster than Kodama (Sup. Fig. 3).

## Discussion

We develop Treeline, a new algorithm for the lossless compression of biobank-scale genetic variation datasets that requires minimal memory overhead. Like existing methods (DeHaas, Pan, and Wei 2025, Shen *et al*. 2026), Treeline leverages linkage disequilibrium and the subsequent redundancy between nearby variants’ carrier sets (Altshuler, Donnelly, and The International HapMap Consortium 2005). Unlike other methods, Treeline employs a sliding window approach over genome variants, resulting in a theoretically guaranteed memory complexity independent of genome length and linear runtime. This memory bound is practically realized on 1000 Genomes and All of Us datasets, where we demonstrate that Treeline requires orders of magnitude less memory than existing methods while maintaining competitive runtimes and compression rates. This memory requirement (0.48 GB / CPU on All of Us v9 chr 1) is sufficiently low to the point that it falls under the limits of traditional compute providers (Amazon Web Services, Inc., n.d., General Purpose VM pricing Google Cloud, n.d.) and even most modern smartphones, culminating in an All of Us v9 chr 1 Treeline compression cost under 30 USD. Kodama achieves the greatest compression ratios of all methods and the recent GRGL 2.12 achieves compression in the least time on All of Us datasets, demonstrating tradeoffs between all methods assayed.

We expect that future improvements to Treeline will focus on its compression rates or runtime, rather than memory. First, we may improve the heuristics underlying Treeline’s “insert” operation, which currently rely jointly on greedy algorithms and genealogical assumptions to resolve a fundamentally NP-hard problem. Second, recombination rate is known to be non-constant across the genome (McVean *et al*. 2004, Myers *et al*. 2005), motivating a genome-window length *k* that changes accordingly throughout Treeline’s scan, rather than being a fixed constant. This speaks either to the use of prior recombination rate estimates or an adaptive system that scales *k* based on current compression performance. Third, we expect that additional codebase improvements – even those relatively disjoint from fundamental algorithmic changes, like employing advanced C++ polymorphic memory resources or low-level machine operations – may confer significant runtime decreases.

Algorithms that allow research groups to losslessly compress biobank-scale genetic variation datasets with minimal resources are generally useful and support association studies, genetic discovery, and other scientific investigations. In principle, compression should be a one-time cost because compressed representations, once computed, can be shared between research groups. However, two practical factors limit this and make low-resource compression more pertinent. Firstly, sharing lossless representations of sensitive datasets such as All of Us or UK Biobank is generally prohibited, incentivising research groups to perform compression individually. Mechanisms by which groups can gain approval to share data exist, but gaining approval can be significantly longer than the time to perform compression itself; as evidence, neither Linear ARGs nor GRGs for either UK Biobank or All of Us datasets are publicly available as of November 2026. Secondly, modern resources frequently undergo reprocessing and additions, and specific research groups are frequently only interested in – and thus only need compressed representations of – subsets of haplotypes or variants. We hope that Treeline, in addition to existing methods, will help research groups more efficiently compress large genetic variation datasets for downstream statistical applications.

## Data Availability

Treeline software, source code, sample data, and documentation is freely available at https://github.com/dfeng314/Treeline and archived at https://doi.org/10.5281/zenodo.25575092. 1000 Genomes datasets are publicly available from the 1000 Genomes Project Consortium at https://ftp.1000genomes.ebi.ac.uk/vol1/ftp/data_collections/1000G_2504_high_coverage/working/20220422_3202_phased_SNV_INDEL_SV/. All of Us Research Program’s Controlled Tier v9 datasets are available to authorized users on the All of Us Researcher Workbench.

## Acknowledgements

We thank the NIH All of Us Research Program for curating and making available its v9 genomic variation datasets and all All of Us participants for their contributions. We also thank Drew DeHaas, whose work on GRGL and developer support enabled GRGL 1000 Genomes benchmarking. We used ChatGPT-6 Pro (OpenAI) to assist with spacing figure subplots and Kodama All of Us benchmarking; all suggestions were evaluated by the authors.

