## Supplemental Information for "Treeline: losslessly compressing genetic variation datasets with minimal memory overhead"

### Supplement

#### Method Hyperparameters

We chose Treeline hyperparameters ($k$, $\alpha$) on real datasets by compressing representative subdatasets with multiple possible values and observing which yielded the best performance. We express hyperparameter $\alpha$ as a scalar between 0 and 100; 0 solely prioritizes nodes most recently used by previous

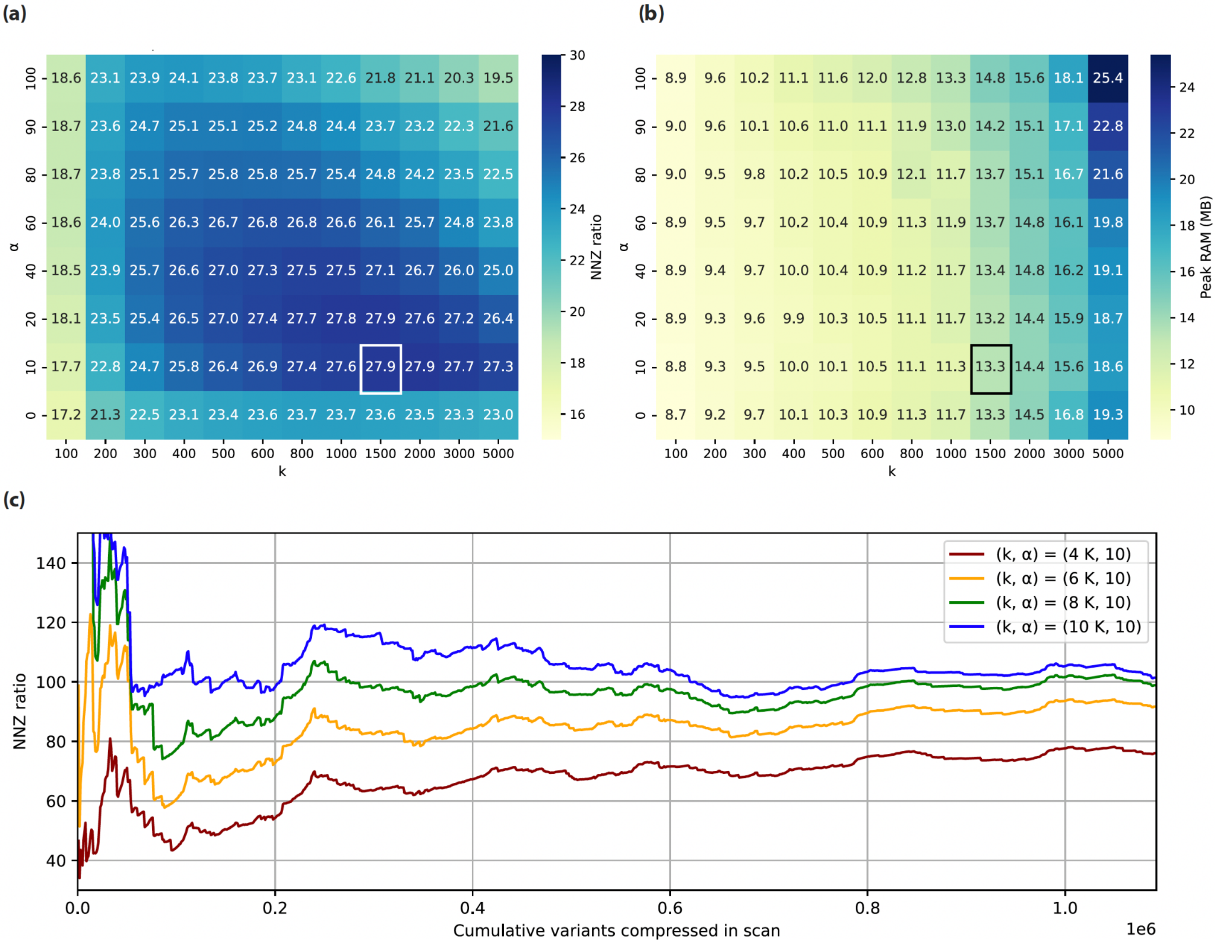



**Supplementary Figure 1.** Choosing Treeline hyperparameters k and $\alpha$ on real datasets. (a-b). NNZ ratios (a) and peak RAM (b) of Treeline compressing 1K Genomes chr 1 genomic subinterval 190 M - 200 M with assayed grid search combinations of k and $\alpha$. $(k, \alpha) = (1,500, 10)$ was ultimately chosen for all 1K genomes compression (boxed) because it achieves optimal compression. (c) Cumulative compressions throughout Treeline's genomic window scan over All of Us v9 chr 21 genomic subinterval 35 M - 38 M with $k \in \{4,000, 6,000, 8,000, 10,000\}$, $\alpha = 10$. $(k, \alpha) = (10,000, 10)$ was ultimately chosen for all All Of Us compression due to diminishing returns with increased k.

variants' encodings (Treeline's genealogically informed heuristic, Methods) and 100 solely prioritizes nodes whose leafset overlaps most with the currently-encoded variant carrier set $C_i$ (Treeline's greedy heuristic, Methods). A grid search of $(k, \alpha)$ over the compression of 1000 Genomes chr 1 subinterval 190 M to 200 M yielded $(k, \alpha) = (1,500, 10)$ as achieving optimal compression without requiring extensive peak memory (Sup. Fig. 1a-b); we chose this for all 1000 Genomes compression. Fixing $\alpha = 10$ and varying $k$ over the more variant-dense All of Us v9 chr 21 genomic subinterval 35 M to 38 M yielded greater compression with higher $k$ but diminishing returns; we thus chose $(k, \alpha) = (10,000, 10)$ for all All of Us v9 dataset compression (Sup. Fig. 1c).

All GRGL hyperparameters were selected from previous work (by default, we use "GRGL" to indicate GRGL version 2.2 unless otherwise mentioned). We used settings --parts 50 --trees 32 --maf-flip for 1000 Genomes as described in GRGL's initial publication on the compression of previous 1000 Genomes datasets (T = 1,600, P = 50) (DeHaas, Pan, and Wei 2025). We used chromosome-specific hyperparameters for All of Us v9 of --trees 3 --parts 350 --maf-flip, --trees 4 --parts 240 --maf-flip, and --trees 4 --parts 70 --maf-flip for chromosomes 1, 11, and 21 respectively; these are from Kodama's benchmarking of GRGL on UK Biobank (Shen *et al.* 2026). GRGL version 2.12 automatically calculates hyperparameters from input (DeHaas *et al.* 2026), so we used all GRGL version 2.12 default settings.

For Kodama, we compressed 1000 Genomes using --partition-size 10000000 and --n-small-blocks 1. We compressed All of Us v9 datasets with the same partition size of --partition-size 10000000, but additionally enabled --n-small-blocks 20, --split-multiallelics, --flip-minor-alleles, and the MSBF recombination method --recombination-method msbf pertaining to Kodama-resolve.

#### Compute Resources and Parallelization

For each method, we compressed 1000 Genomes' 22 autosomal datasets with a slurm job running 6 datasets concurrently (1 CPU per dataset, no parallelization) via Snakemake (Mölder *et al.* 2021). Slurm jobs were allocated with 20 GB (Treeline) or 200 GB (all other methods).

All of Us v9 dataset compression was conducted exclusively on the official All of Us Workbench. We used Workbench Jupyter app machine instances for Treeline, GRGL, and GRGL version 2.12 and dsub job submissions for Kodama due to its higher memory requirements. We ran Treeline on a n1-highcpu-32-provisioned Jupyter app with 32 CPUs, 28.8 GB memory, and 2 TB of disk space because it was the lowest memory-to-CPU ratio configuration available on the All of Us Workbench in us-central1. We ran GRGL and GRGL version 2.12 on an n1-standard-32-provisioned Jupyter app with 32 CPUs, 120 GB memory, and 2 TB of disk space; we chose this device because GRGL requires more memory than an n1-highcpu-32 and this configuration, barring memory, was otherwise equivalent. We parallelized both Treeline and GRGL-construct (both GRGL and GRGL version 2.12) with 28 CPUs each, reserving 4 CPUs for profiling overhead. The one exception was GRGL-construct on chr 1 with GRGL version 2.12, which resulted in an out-of-memory error with 28 CPUs; this was instead run with 14 CPUs (achieving a peak total RAM of 102.7 GB out of the 120 GB available, Sup. Table 1).

Kodama's dsub pipeline internally consists of 4 sequentially ordered steps labelled step 1, step 2, step 3, and step 5. Kodama-brick corresponds to step 1; Kodama-resolve corresponds to all remaining steps run in sequence. Steps 1, 2, and 3 were each parallelized, with all memory allocations and runtime per-job shown in Sup. Fig. 2.

#### Pre- and Post- processing

By default, .vcfs (or .vcf.gzs) record large numbers of noncarriers per variant that are the direct complement of carriers and thus uninformative. GRGL versions 2.2 and 2.12 therefore recommend as input .igd files, which are intermediate compressed .vcf representations (DeHaas and Wei 2025). IGD conversion includes removing noncarrier indices and thus expedites data reading downstream. We pre-processed all datasets via IGD and used these files as input to GRGL versions 2.2 and 2.12. We designed a more primitive, optional pre-processing script for Treeline that reads .vcfs and outputs carrier indices only, and we used this script prior to all Treeline compression. We profiled these preprocessing scripts and found that the required memory is predictably negligible; we chose to report their runtimes separate from that of GRGL, GRGL version 2.12, and Treeline under the rationale that reading and writing carriers from .vcfs is algorithmically trivial and disjoint from methods' logic.

We additionally designed an optional script downstream of Treeline, "reduce," which copies Treeline output but removes non variant-mapped nodes with indegree and outdegree $(x, y) \in \{(2, 2), (2, 3), (3, 2)\}$ (Methods). This is motivated by the fact that final disk size is governed by the number of edges plus the number of nodes, but matrix multiplication is disproportionately dependent on the number of nodes. Therefore, removing these nodes and directly reconnecting their $x \in \{2, 3\}$ parents with $y \in \{2, 3\}$ children maintains an accurate GRG and can expedite multiplication (Sup. Fig. 3). This software confers a negligible change to disk size (note that removing a node with indegree or outdegree 3 removes one node

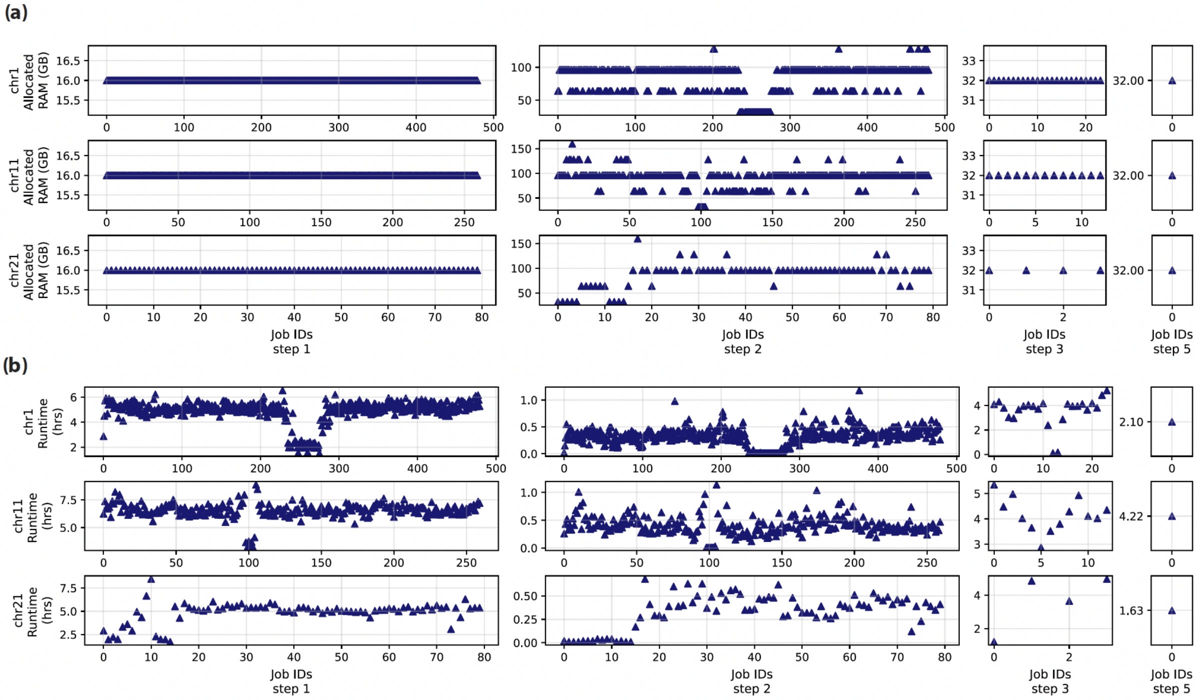


**Supplementary Figure 2.** Per-job Kodama dsub profiling on All of Us v9. (a) Dsub Kodama jobs and their allocated memory requirements across Kodama-brick (step 1) and Kodama-resolve (steps 2, 3, and 5) over All of Us v9 chromosomes 1, 11, and 21. (b) Dsub Kodama jobs and their runtimes across Kodama-brick and Kodama-resolve over All of Us v9 chromosomes 1, 11, and 21.

but adds one edge), operates in negligible time, and requires less RAM than available on a n1-highcpu-32 (7.7 minutes, 0.52 GB / CPU on All of Us v9 chr 1), so we ran this by default on all Treeline outputs. We additionally casted all Treeline graph outputs to .h5s in the same format of Kodama with a Python script prior to measuring disk size; this casting similarly requires negligible time and less RAM than available on a n1-highcpu-32 (1.9 minutes, 0.32 GB / CPU on All of Us v9 chr 1). We include all pre- and post-processing runtimes and memory requirements in Sup. Table 1.

#### Matrix Multiplication Benchmarking

We benchmarked the matrix multiplication runtimes of Treeline and Kodama output on All of Us v9 chr 21 (Fig. 2c) and 1000 Genomes chr 21 with pseudorandom normal vectors generated with the same seed between methods. On 1000 Genomes chr 21, we profiled 10,000 vectors and found that Treeline and Kodama require 12.1 and 15.4 minutes, respectively. Therefore, Treeline is faster by 21.4%. We additionally profiled the multiplication runtime of Treeline's output without performing the "reduce" operation described above; unreduced Treeline output requires 15.3 minutes, demonstrating that Treeline output reduction decreased multiplication runtime (Sup. Fig. 3).

#### Profiling and Cost Calculation

A shell script wrapper measured all methods' RAM (excluding Kodama on All of Us, which we describe below) via their resident set size with the Linux command awk '/^VmRSS:/ {print $2}' "/proc/$pid/status"-per descendent process. This script additionally measures runtime by logging RAM in set time intervals until root process completion. Kodama's higher memory requirements on All of Us v9 datasets necessitated custom dsub workflows; we profiled peak RAM as memory allocated per-job, which necessarily upper-bounds used RAM, and profiled runtime with dsub logs directly.

The number of edges in methods' GRGs or Linear ARGs was determined before postprocessing using their respective libraries and software versions. We critically note one exception: GRGL version 2.2 documents edge indices with 32 bits (GitHub, 2025), but the edge count necessary to compress All of Us v9 chr 1 exceeds $2^{32}$. GRGL's directly-reported edge count on chr 1 was 513,643,683, which is several

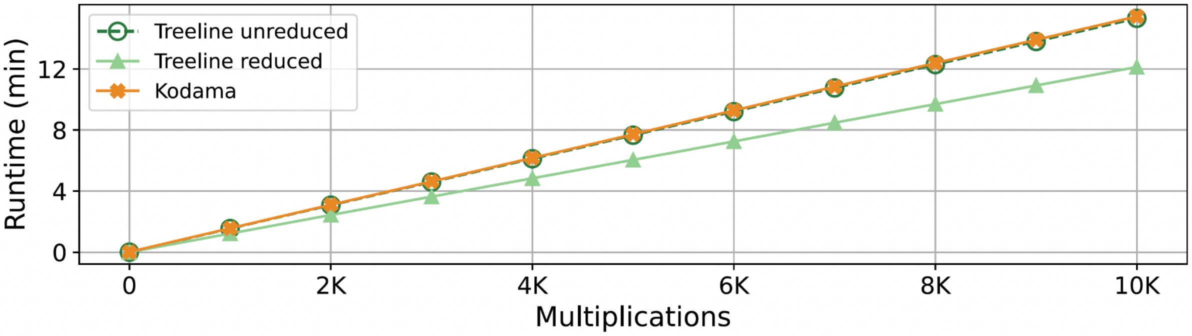


**Supplementary Figure 3.** Matrix multiplication runtime profiling of Treeline and Kodama on 1000 Genomes chromosome 21. We show the the runtimes achieved by Treeline output both before ("unreduced") and after ("reduced") applying the "reduce" operation.

times lower than that achieved on chr 11. Rather than assume the cause of this to be overflow and add $2^{32}$ directly, we instead performed GRGL-merge on specifically All of Us v9 chr 1 with GRGL version 2.3, which immediately follows 2.2 and documents an increased limit. The resulting edge count is 4,820,319,103, which is concordant with an overflow-corrected 2.2 value within 0.24%. All other GRGL chr 1 metrics were calculated from the output created by version 2.2 (Sup. Table 1).

| | | | 1K Genomes Datasets | | | All of Us v9 Datasets | | |
|---|---|---|---|---|---|---|---|---|
| Algorithm | Step | Metric | chrs 15 - 22 | chrs 8 - 14 | chrs 1 - 7 | chr 21 | chr 11 | chr 1 |
| | | haplotype count ($n$) | 6404 | 6404 | 6404 | 1071324 | 1071324 | 1071324 |
| | | variant count ($m$) | 13893501 | 22102916 | 34695598 | 14151686 | 50946740 | 82541370 |
| | | summed carrier count | 3825684070 | 6402701750 | 9918008240 | 46093318863 | 167063911606 | 253442444254 |
| | | disk size (GB) | 5.422 | 8.692 | 13.606 | 60.353 | 219.816 | 354.722 |
| (N/A) Pre-processing | IGD conversion (GRGL / GRGL version 2.12) | peak RAM (GB) | 0.316 | 0.472 | 0.696 | 4.462 | 9.442 | 12.205 |
| | | wall clock time (hours) | 0.322 | 0.507 | 0.798 | 3.406 | 12.983 | 21.854 |
| | | CPU count | 1 | 1 | 1 | 28 | 28 | 28 |
| | | peak RAM (GB/CPU) | 0.316 | 0.472 | 0.696 | 0.159 | 0.337 | 0.436 |
| | Non-carrier removal (Treeline) | peak RAM (GB) | 0.007 | 0.007 | 0.008 | 4.362 | 4.324 | 4.398 |
| | | wall clock time (hours) | 0.377 | 0.601 | 0.949 | 5.637 | 18.123 | 29.229 |
| | | CPU count | 1 | 1 | 1 | 28 | 28 | 28 |
| | | peak RAM (GB/CPU) | 0.007 | 0.007 | 0.008 | 0.156 | 0.154 | 0.157 |
| GRGL (version 2.2) | GRGL-construct | peak RAM (GB) | 0.118 | 0.162 | 0.205 | 17.688 | 27.850 | 38.510 |
| | | wall clock time (hours) | 23.434 | 47.629 | 99.961 | 45.674 | 51.456 | 150.607 |
| | | CPU count | 1 | 1 | 1 | 28 | 28 | 28 |
| | | peak RAM (GB/CPU) | 0.118 | 0.162 | 0.205 | 0.632 | 0.995 | 1.375 |
| | GRGL-merge | peak RAM (GB) | 1.555 | 2.178 | 3.405 | 25.222 | 68.498 | 109.366 |
| | | wall clock time (hours) | 0.070 | 0.109 | 0.176 | 0.938 | 4.064 | 6.705 |
| | | CPU count | 1 | 1 | 1 | 1 | 1 | 1 |
| | | peak RAM (GB/CPU) | 1.555 | 2.178 | 3.405 | 25.222 | 68.498 | 109.366 |
| | | edge count | 249029878 | 349559942 | 564854403 | 1023173756 | 3306201800 | 4820319103 * |
| | | NNZ Ratio | 15.362 | 18.316 | 17.559 | 45.049 | 50.530 | 52.578 |
| | | compr. disk size (GB) | 0.955 | 1.421 | 2.229 | 2.481 | 7.766 | 12.120 |
| | | disk factor | 5.676 | 6.117 | 6.104 | 24.325 | 28.304 | 29.267 |
| GRGL version 2.12 | GRGL-construct | peak RAM (GB) | 0.451 | 0.517 | 0.615 | 57.858 | 105.533 | 102.703 |
| | | wall clock time (hours) | 1.637 | 3.011 | 6.685 | 1.210 | 2.763 | 8.037 |
| | | CPU count | 1 | 1 | 1 | 28 | 28 | 14 |
| | | peak RAM (GB/CPU) | 0.451 | 0.517 | 0.615 | 2.066 | 3.769 | 7.336 |
| | GRGL-merge | peak RAM (GB) | 1.552 | 2.241 | 3.496 | 16.574 | 48.895 | 81.982 |
| | | wall clock time (hours) | 0.028 | 0.050 | 0.080 | 0.175 | 0.575 | 1.138 |
| | | CPU count | 1 | 1 | 1 | 1 | 1 | 1 |
| | | peak RAM (GB/CPU) | 1.552 | 2.241 | 3.496 | 16.574 | 48.895 | 81.982 |
| | | edge count | 252280212 | 343983697 | 513978864 | 636251853 | 1696655339 | 2857085713 |
| | | NNZ Ratio | 15.164 | 18.613 | 19.297 | 72.445 | 98.467 | 88.707 |
| | | compr. disk size (GB) | 1.110 | 1.629 | 2.494 | 2.230 | 6.610 | 11.078 |
| | | disk factor | 4.885 | 5.336 | 5.456 | 27.060 | 33.254 | 32.022 |

**Supplementary Table 1.** All uncompiled benchmarking results. We document all measured RAM requirements, runtimes, file sizes, edge counts, and runtime details pertaining to all methods assayed (Treeline, GRGL, GRGL version 2.12, and Kodama) over all 1K Genomes and All of Us v9 datasets. We additionally profiled runtimes and memory requirements of all pre- and post- processing steps for GRGL, GRGL version 2.12, and Treeline. We indicate the edge count of GRGL on All of Us v9 chr 1, which was measured after applying GRGL-merge version 2.3 rather than version 2.2, with an asterisk. (Table continued on next page.)

| Algorithm | Step | Metric | 1K Genomes Datasets | | | All of Us v9 Datasets | | |
|---|---|---|---|---|---|---|---|---|
| | | | chrs 15 - 22 | chrs 8 - 14 | chrs 1 - 7 | chr 21 | chr 11 | chr 1 |
| | | haplotype count ($n$) | 6404 | 6404 | 6404 | 1071324 | 1071324 | 1071324 |
| | | variant count ($m$) | 13893501 | 22102916 | 34695598 | 14151686 | 50946740 | 82541370 |
| | | summed carrier count | 3825684070 | 6402701750 | 9918008240 | 46093318863 | 167063911606 | 253442444254 |
| | | disk size (GB) | 5.422 | 8.692 | 13.606 | 60.353 | 219.816 | 354.722 |
| Kodama | Kodama-brick | peak RAM (GB) | 2.083 | 2.063 | 2.102 | 16.000 | 16.000 | 16.000 |
| | | Total job time (hours) | 1.999 | 3.114 | 4.884 | 390.75 | 1704.51 | 2346.31 |
| | | CPU count | 1 | 1 | 1 | 1 | 1 | 1 |
| | | peak RAM (GB/CPU) | 2.083 | 2.063 | 2.102 | 16.000 | 16.000 | 16.000 |
| | Kodama-resolve | peak RAM (GB) | 12.945 | 12.610 | 10.755 | 160.000 | 160.000 | 128.000 |
| | | Total job time (hours) | 1.395 | 2.056 | 3.086 | 43.19 | 163.76 | 245.29 |
| | | CPU count | 1 | 1 | 1 | 1 | 1 | 1 |
| | | peak RAM (GB/CPU) | 12.945 | 12.610 | 10.755 | 160.000 | 160.000 | 128.000 |
| | | edge count | 194547605 | 272519126 | 414973767 | 383526752 | 1075911264 | 1841965913 |
| | | NNZ Ratio | 19.665 | 23.495 | 23.900 | 120.183 | 155.277 | 137.593 |
| | | compr. disk size (GB) | 0.678 | 0.987 | 1.515 | 1.355 | 4.088 | 6.904 |
| | | disk factor | 7.996 | 8.810 | 8.979 | 44.543 | 53.764 | 51.381 |
| Treeline | | peak RAM (GB) | 0.015 | 0.016 | 0.022 | 11.958 | 12.496 | 13.464 |
| | | wall clock time (hours) | 1.743 | 2.647 | 3.994 | 3.673 | 15.348 | 23.268 |
| | | CPU count | 1 | 1 | 1 | 28 | 28 | 28 |
| | | peak RAM (GB/CPU) | 0.015 | 0.016 | 0.022 | 0.427 | 0.446 | 0.481 |
| | | edge count | 220205672 | 300550660 | 448352471 | 591116796 | 1597606325 | 2735709716 |
| | | NNZ Ratio | 17.373 | 21.303 | 22.121 | 77.977 | 104.571 | 92.642 |
| | | compr. disk size (GB) | 0.744 | 1.078 | 1.629 | 2.047 | 5.414 | 9.072 |
| | | disk factor | 7.289 | 8.061 | 8.350 | 29.481 | 40.604 | 39.103 |
| (N/A) Post-processing | Reduce (Treeline) | peak RAM (GB) | 0.088 | 0.121 | 0.196 | 10.584 | 12.831 | 14.581 |
| | | wall clock time (hours) | 0.023 | 0.030 | 0.045 | 0.063 | 0.077 | 0.128 |
| | | CPU count | 1 | 1 | 1 | 28 | 28 | 28 |
| | | peak RAM (GB/CPU) | 0.088 | 0.121 | 0.196 | 0.378 | 0.458 | 0.521 |
| | .h5 cast, (Treeline) | peak RAM (GB) | 0.165 | 0.204 | 0.290 | 3.393 | 6.099 | 9.013 |
| | | wall clock time (hours) | 0.009 | 0.013 | 0.018 | 0.006 | 0.011 | 0.032 |
| | | CPU count | 1 | 1 | 1 | 28 | 28 | 28 |
| | | peak RAM (GB/CPU) | 0.165 | 0.204 | 0.290 | 0.121 | 0.218 | 0.322 |

**Supplementary Table 1,** continued.

Treeline's, GRGL's, and GRGL version 2.12's compute costs were calculated by multiplying their runtimes by the hourly cost of their Jupyter app machine instances (1.25, 1.63, and 1.63 USD, respectively). Kodama's cost was calculated by summing over the cost of all dsub jobs; the cost of each job was computed by multiplying the job's runtime with the job's allocated machine cost. Machine cost, in turn, was calculated by the official Google Cloud-supplied (General Purpose VM pricing, Google Cloud, n.d.) expression (assuming 2 TB disk storage) of: USD per hour = 0.031611(CPU count) + 0.004237(RAM in GBs) + 0.11222016. We note that this formula is concordant with the costs of Treeline's and GRGL's allocated machines within one cent.

#### Restatement of AI Use

In this work, we used ChatGPT-6 Pro (OpenAI) to assist with spacing matplotlib figure subplots and Kodama All of Us benchmarking. All suggestions were evaluated by the authors.
